# Segmentation Architecture, Not Pixel Accuracy, Determines Topological Recoverability in Epithelial Tissue Analysis

**DOI:** 10.64898/2026.11.30.769759

**Authors:** Jada Adger, Naima Naheed

**Affiliations:** Department of Engineering and Computer Science, Benedict College, Columbia, SC 29204, USA

**Keywords:** Image segmentation, deep learning, biomedical image analysis, evaluation metrics, measurement reliability, epithelial tissue, vision transformers, U-Net, Segment Anything, microscopy

## Abstract

Deep learning segmentation is increasingly used to produce quantitative biological measurements, yet segmentation models are usually evaluated by pixel overlap (IoU) rather than by the reliability of the measurements they produce. We study this gap in epithelial tissue analysis, where every downstream statistic depends on correctly recovered cell boundaries. We evaluate three segmentation models—a trained U-Net baseline, a trained transformer segmenter (SegFormer, MiT-B2 encoder), and a zero-shot promptable foundation model (Segment Anything, ViT-B)—across Drosophila pupal-wing epithelium (fluorescence, membrane segmentation) and two nuclei datasets, BBBC039 and the 2018 Data Science Bowl (DSB2018), both filled-object segmentation. On the epithelial task we additionally benchmark a zero-shot generalist instance segmenter (Cellpose) to test whether recovering cells directly, without an explicit membrane-segmentation step, offers a shortcut to correct topology. On the nuclei tasks U-Net and SegFormer are statistically comparable across three seeds; on the membrane task U-Net leads decisively (0.82 vs 0.56 IoU, a gap robust across seeds). Crucially, we measure the downstream consequence by extracting cell-neighbour (polygon) topology from the epithelial predictions over a held-out, pre-specified validation window: U-Net recovers the ground-truth distribution almost exactly (63.3% vs 63.8% six-sided cells, mean over three training seeds; 6,808 vs 6,793 cells), and Cellpose, run zero-shot, does equally well (65.4%), whereas SegFormer collapses (14.4% hexagonal, nearly half its cells lost as broken membranes merge neighbours). Strikingly, Cellpose and SegFormer attain near-identical boundary overlap (membrane IoU ~ 0.56) yet opposite topology—pixel IoU does not predict downstream topology; what matters is whether cells are recovered as closed regions. Segment Anything fails on all three datasets and is roughly 60–100 × slower. In our experiments, whether a model recovers cells as closed regions, not its pixel accuracy, determines whether tissue topology is recoverable: for autonomous tissue analysis, a lightweight trained CNN was both accurate and structurally reliable.

## I. INTRODUCTION

**E**PITHELIAL tissues organize into space-filling polygonal mosaics whose statistics, most famously a predominance of six-sided cells [9], encode mechanical and developmental information. Quantitative pipelines such as TissueMiner [1] recover this topology from time-lapse microscopy, but every such pipeline inherits the quality of an upstream segmentation step: if the cell boundaries are wrong, the recovered topology is wrong. Automating this segmentation is therefore the central enabling problem for autonomous tissue analysis.

Two families of segmentation models are now in routine use. Convolutional encoder-decoder models such as U-Net [2] remain strong baselines, while transformer-based segmenters such as SegFormer [3] and promptable foundation models such as the Segment Anything Model (SAM) [4] promise broader generalization. Which to choose is usually decided on a single benchmark. That is the wrong question for an autonomous system, whose inputs vary in modality (brightfield vs. fluorescence) and in task (detecting compact objects vs. tracing thin boundaries). What matters is not which model wins one contest, but how each model degrades as conditions shift. This is precisely the notion of resilience.

More broadly, deep learning segmentation is now a routine instrument for biological measurement, and its errors propagate silently into the statistics reported downstream. A model that scores well on IoU can still produce a biologically wrong result. Reliable AI-based measurement therefore requires evaluation on the quantity the scientist actually uses. This paper provides such an evaluation for epithelial topology.

We therefore frame this work as a cross-domain study rather than a leaderboard. We run the same three trained/zero-shot models across three datasets chosen to vary modality and task, and we add a fourth, purpose-built zero-shot baseline on the epithelial task alone. We then read the results within each dataset. The gaps between domains, not a single top score, are the result.

## II. CONTRIBUTIONS

1. A topology-based evaluation protocol that judges a segmentation model by the biological measurement it supports (the cell-neighbour polygon distribution), rather than by pixel overlap alone. The protocol is model-agnostic and applies to any segmenter that produces closed cell regions.
2. A controlled cross-domain comparison of U-Net, SegFormer, and SAM across fluorescence membranes, fluorescence nuclei, and mixed-modality nuclei, under one identical train/validation protocol and metric set.
3. The finding that transformer competitiveness is task-dependent: SegFormer matches U-Net on filled-object (nuclei) segmentation across both modalities, but is substantially worse on thin-membrane segmentation.
4. A negative result for zero-shot foundation models: SAM is both far less accurate and roughly 60–100 × slower than either trained model on all three datasets.
5. A self-contained, reproducible pipeline that builds all three datasets (including membrane masks derived from TissueMiner label images) and trains and evaluates all models from public sources.

## III. DATASETS AND TASK DEFINITIONS

We use three datasets (Table 1). They differ along two axes by design: imaging modality and segmentation task.

**TABLE 1.** The three datasets used in this study.

| **Dataset** | **Domain** | **Task** | **Mask** |
|---|---|---|---|
| *Drosophila* epithelium | Fluorescence | Membrane | Thin boundaries |
| BBBC039 | Fluorescence | Object | Filled nuclei |
| DSB2018 | Mixed bright-field | Object | Filled nuclei |

### a: Drosophila epithelium (membrane task)

The TissueMiner demo dataset [1]—71 consecutive fluorescence frames of a developing Drosophila pupal wing from the Etournay laboratory. Each frame ships with a label image in which white pixels mark cell boundaries. We extract those boundaries as a binary membrane mask; the foreground is a thin (~1 px) network of lines, not a filled region.

### b: BBBC039 (fluorescence nuclei, object task)

A fluorescence nuclei dataset from the Broad Bioimage Benchmark Collection [8]. Per-cell label masks are binarized to filled-nucleus foreground.

### c: DSB2018 (mixed-modality nuclei, object task)

The 2018 Data Science Bowl training set [7], in which each image carries one mask per nucleus; we union these into a single filled-object mask.

Because the three datasets pose different tasks, models are compared within a dataset, never across. In particular, membrane IoU is not commensurate with object IoU (Section VI-A). U-Net, SegFormer, and SAM are evaluated on all three datasets; Cellpose is evaluated zero-shot on the epithelial dataset only, as a purpose-built instance segmenter whose native output (cell instances, not membranes) makes it a natural point of comparison specifically for the topology question of Section IV-D.

## IV. METHODS

### A. MODELS

#### U-Net

A four-level convolutional encoder–decoder (channel widths 64–512) with skip connections, batch normalization, and ReLU, following [2]. This implementation is trained from scratch, with no pretrained backbone, unlike SegFormer’s pretrained encoder (below). Throughout this paper, “U-Net” refers to this specific implementation; we use “CNN” only in the general architectural sense to distinguish convolutional from transformer-based models.

#### SegFormer

A hierarchical transformer segmenter with the MiT-B2 (Mix Transformer, scale B2) encoder pretrained on ImageNet [3], [10], with a lightweight all-MLP decode head and a single-channel binary output.

#### SAM (zero-shot)

The Segment Anything Model with a ViT-B backbone [4], run as an automatic mask generator with no task-specific training. Its class-agnostic mask proposals are unioned into a foreground map and scored against the ground truth.

#### Cellpose (zero-shot baseline)

Cellpose-SAM [6], the current SAM-backbone version of the Cellpose generalist instance segmenter [5] (Cellpose v4.2.1.1, default `cpsam` model), run zero-shot on the epithelial frames. Zero-shot inference is deterministic: three repeated runs produced identical masks, so no seed variance applies. Unlike the others it outputs cell instances directly, so its topology is read from those labels with no membrane-recovery step; for an IoU figure comparable to the membrane models we derive a membrane from the boundaries between its instances.

### B. MEMBRANE MASK CONSTRUCTION

For the epithelial frames, the membrane mask is the set of white boundary pixels in the TissueMiner label image. Because these boundaries are ~ 1 px wide and would fragment under downsampling, we apply a single-iteration morphological dilation with a 3 × 3 structuring element before resizing (`MEMBRANE_DILATE`= 1). We additionally report the undilated (`MEMBRANE_DILATE`= 0) result for transparency in Section VII.

### C. TRAINING AND EVALUATION PROTOCOL

All models share one protocol. Images are resized to 256 × 256. Trainable models (U-Net, SegFormer) use a combined binary cross-entropy and Dice loss, the AdamW optimizer, and a fixed decision threshold of 0.4 for binarization. Each dataset is split into training and validation only—no separate test set; the epithelial split is a forward-in-time block (the final 14 of 71 frames). We report IoU and F1 on the validation split and per-image inference time measured on the same validation set. All experiments use a single NVIDIA T4 GPU. SAM is evaluated zero-shot on the same validation images.

### D. TOPOLOGY EXTRACTION

To assess downstream usability we recover the cell-neighbour (polygon) graph from each binary membrane prediction: cells are the connected regions enclosed by the membrane network (4-connectivity, so a one-pixel membrane fully separates two neighbours), connected regions smaller than 8 px are removed as noise, each cell is grown by 2 px (`skimage.segmentation.expand_labels`) so neighbours meet across the thin membrane, and a cell’s polygon class is its number of distinct neighbours; cells touching the image border are excluded as incomplete. This is the neighbour-counting operation that underlies TissueMiner’s topology analysis [1], applied identically to the ground truth and to both models’ predictions. Because a broken membrane lets adjacent cells merge through the gap, this measure is far more sensitive to segmentation quality than pixel IoU. Because the hexagonal fraction of this tissue rises over the course of the recording rather than sitting at a fixed value—across all 71 frames it has mean 57.8%, minimum 47.6%, and maximum 66.8%—we fix the window over which ground truth is defined before computing any topology result, rather than choosing a frame after seeing how close it lands to a benchmark. We use the same held-out validation block already defined for the IoU/F1 evaluation (the final 14 of 71 frames, as in Section IV-C): over that block this pipeline’s ground-truth hexagonal fraction is 63.8% (6,793 pooled cells), and we quantify each model by its gap to that value. As an independent cross-check, a second, bond-level topology extraction (TissueMiner-style neighbour counting on the raw cell-shape data, rather than connected components on the binary mask) gives a closely consistent estimate for the final 5 frames of the same recording: 65.1% ± 1.1% hexagonal (mean ± SD), 489.8 ± 2.6 cells per frame—supporting the reading that this window captures the tissue’s near-equilibrium state rather than an arbitrary or favorable snapshot. We additionally note that this pipeline’s ground-truth hexagonal fraction differs from the value obtained with TissueAnalyzer (47.7%) owing to differing polygon-boundary conventions; we therefore use the within-pipeline ground-truth distribution as the reference and quantify each model by its gap to that reference, rather than to the TissueAnalyzer number. This topology analysis draws on a single 71-frame recording; Section VII discusses the resulting limitation on independence between train and validation frames.

## V. RESULTS

Table 2 reports IoU, F1, and inference time for every model on every dataset. U-Net and SegFormer values are 3-seed means (see Table 4 for SD); SAM is zero-shot and deterministic, so a single run is reported.

**TABLE 2.**
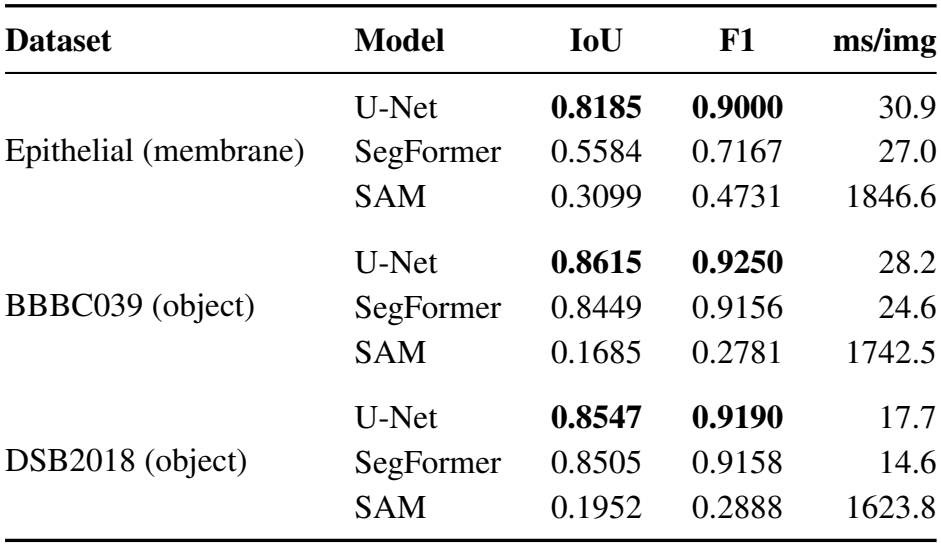
Cross-domain results (U-Net/SegFormer: 3-seed mean; SAM: zero-shot, single run). Compare models *within* a dataset. Membrane IoU (epithelial) is not comparable to object IoU (nuclei).

| **Dataset** | **Model** | **IoU** | **F1** | **ms/img** |
|---|---|---|---|---|
| Epithelial (membrane) | U-Net | **0.8185** | **0.9000** | 30.9 |
|  | SegFormer | 0.5584 | 0.7167 | 27.0 |
|  | SAM | 0.3099 | 0.4731 | 1846.6 |
| BBBC039 (object) | U-Net | **0.8615** | **0.9250** | 28.2 |
|  | SegFormer | 0.8449 | 0.9156 | 24.6 |
|  | SAM | 0.1685 | 0.2781 | 1742.5 |
| DSB2018 (object) | U-Net | **0.8547** | **0.9190** | 17.7 |
|  | SegFormer | 0.8505 | 0.9158 | 14.6 |
|  | SAM | 0.1952 | 0.2888 | 1623.8 |

### A. NUCLEI: U-NET AND SEGFORMER ARE COMPARABLE

On both nuclei datasets the two trained models are close, and three-seed runs (Table 4) sharpen the comparison. On BBBC039 U-Net holds a small edge—0.862 ± 0.011 versus SegFormer 0.845 ± 0.005 IoU, a difference of 0.017. A Welch’s two-sample *t*-test on the reported per-model means and SDs (*n* = 3 seeds each) gives *t*(2.8) = 2.33, *p* = 0.108: not significant at this sample size, though the effect size is large (Cohen’s *d* = 1.90). On DSB2018 the seeds are tighter and U-Net again holds a small but consistent edge— 0.855 ± 0.002 versus 0.851 ± 0.0004, a difference of 0.004 (*t*(2.1) = 3.12, *p* = 0.083, *d* = 2.54). With only three seeds per architecture neither test has the power to reach conventional significance, and both use published summary statistics rather than the original paired per-seed values, so these are best read as lower-powered, approximate tests; the consistently large effect sizes suggest the small architectural gap is real even though this study is underpowered to confirm it formally. Either way the nuclei-task gap (≤ 0.02) is roughly an order of magnitude below the membrane gap. SegFormer is the faster of the two at inference (15–27 ms vs. 18–31 ms). Across a fluorescence set and a mixed-modality set, then, the transformer matches the CNN on filled-object segmentation and runs more quickly.

### B. MEMBRANES: A LARGE ARCHITECTURE GAP

The two architectures diverge sharply on the epithelial membrane task: U-Net reaches 0.819 IoU while SegFormer reaches only 0.558—a gap of 0.26 IoU on identical images, against the sub-0.02 differences seen on nuclei. Fig. 1 localizes the source: U-Net recovers a largely continuous boundary network (true positives), whereas SegFormer leaves frequent breaks in the membrane mesh (false negatives). The transformer’s competitiveness is thus task-dependent— strong on compact objects, markedly weaker on thin continuous boundaries, where U-Net’s high-resolution skip connections appear to preserve fine structure. This gap is robust to random initialization: across three seeds the membrane IoU is 0.819 ± 0.024 for U-Net and 0.558 ± 0.004 for SegFormer (Section VII).

**FIGURE 1.**
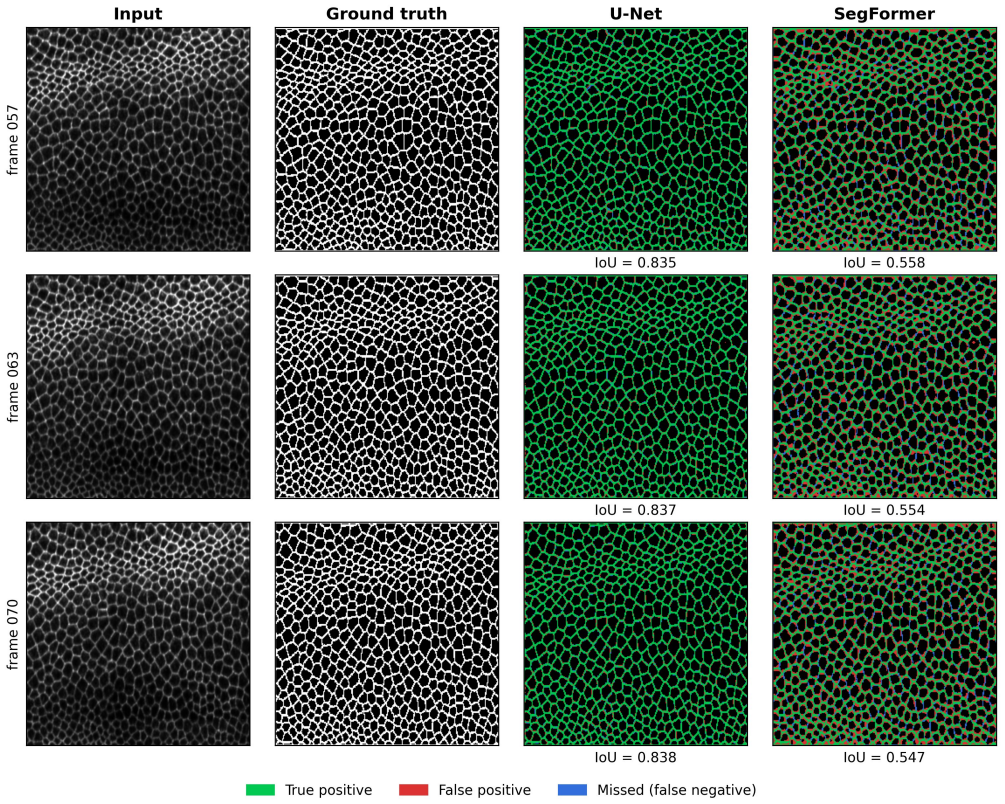
Epithelial membrane segmentation, U-Net vs. SegFormer. Columns: input, ground-truth membranes, U-Net, SegFormer. Overlay colors decompose each prediction against the ground truth: green = correctly found boundary (true positive), red = false positive, blue = missed boundary (false negative). SegFormer’s misses appear as blue gaps in the mesh.

### C. TOPOLOGY RECOVERY: THE DOWNSTREAM CONSEQUENCE

Membrane IoU counts pixels; what matters for tissue analysis is whether the segmentation yields the correct topology. We extracted the polygon-class distribution from each model’s epithelial predictions with the procedure of Section IV-D, applied identically to the ground truth, and compared the recovered distributions and the fraction of six-sided (hexagonal) cells (Table 3, Fig. 2).

**TABLE 3.**
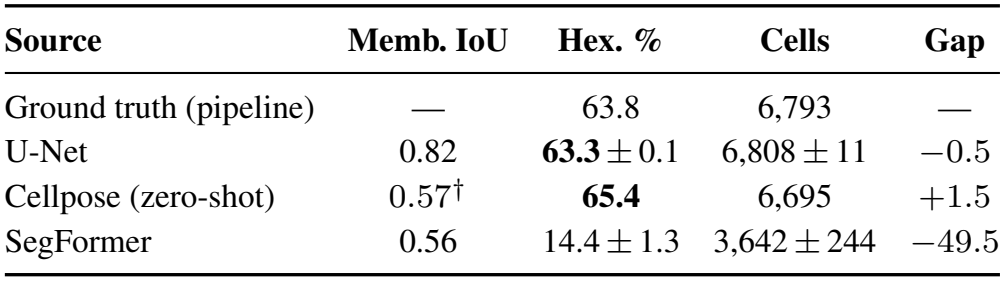
Topology recovery on the epithelial validation frames (the final 14 of 71 frames, the same window used for IoU/F1 in Table 2, fixed *a priori* rather than chosen post hoc). U-Net and the Cellpose baseline reproduce the ground-truth cell-neighbour distribution; SegFormer collapses. Note that Cellpose and SegFormer have near-identical membrane IoU yet opposite topology—pixel overlap does not predict topology. Membrane IoU for Cellpose (*†*) is derived from its instance boundaries (a proxy); its native output is the instance labels used for topology. This derived IoU depends on the boundary dilation used (0.64, 0.57, and 0.43 for 0, 1, and 2 px; 1 px matches the ground-truth membrane construction), whereas its topology is identical under every setting. U-Net and SegFormer values are mean *±* sample SD over three training seeds; Cellpose is deterministic. Gap is in percentage points vs. the within-pipeline ground truth, computed from unrounded values. The full 71-frame trajectory (mean 57.8%, range 47.6–66.8%) is reported in Section IV-D.

**FIGURE 2.**
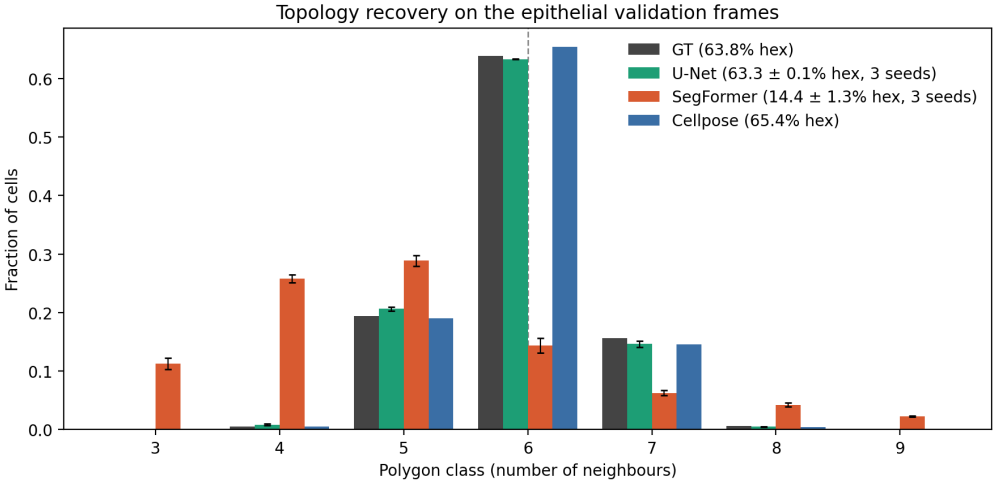
Recovered polygon-class distribution on the epithelial validation frames. U-Net (green) and the Cellpose baseline (blue) overlap the ground truth (grey) across every class, peaking at the six-sided cells (dashed line). SegFormer (orange) is shifted toward low polygon classes—the signature of cells merging through broken membranes—with its hexagonal fraction collapsing from 63.8% to 14.4%, despite a membrane IoU comparable to Cellpose’s. U-Net and SegFormer bars are means over three training seeds; error bars show the sample SD.

The result is decisive. U-Net reproduces the ground-truth topology almost exactly: a hexagonal fraction of 63.3 ± 0.1% (mean ± SD over three training seeds) against the validation-block ground-truth of 63.8%—a gap of 0.5 points—and 6,808 recovered cells against 6,793, tracking the ground truth across the entire distribution rather than only at the hexagonal peak. The purpose-built instance segmenter Cellpose, run zero-shot, recovers the topology equally well (65.4% hexagonal, +1.5 points; 6,695 cells). SegFormer collapses: a hexagonal fraction of only 14.4 ± 1.3% (− 49.5 points) and just 3,642 recovered cells—nearly half the tissue lost. These gaps hold frame by frame: across the 14 validation frames, U-Net’s per-frame error ranges from − 2.8 to +0.9 points (mean absolute error 0.7), Cellpose’s from +0.4 to +3.2 (mean absolute error 1.5), and SegFormer’s from − 56.7 to − 43.7 (mean absolute error 49.5). Because the 14 frames come from a single recording, we report these errors descriptively rather than as a significance test. Its broken membranes let neighbouring cells merge through the gaps, shifting mass toward low polygon classes (three- and four-sided) and erasing the hexagonal signature (Fig. 2). This 63.8% reference describes the held-out validation block specifically, not the recording as a whole: across all 71 frames the hexagonal fraction rises from a minimum of 47.6% to a maximum of 66.8% (mean 57.8%), consistent with an actively remodeling, pre-equilibrium tissue whose topology only approaches its mature value in the later frames that make up the validation block (Section IV-D).

The Cellpose row exposes the deeper point. Its boundaries overlap the annotated membrane only moderately—a derived membrane IoU of 0.57 (0.5686 ± 0.0032 SD across the 14 validation frames), essentially the same as SegFormer’s 0.56 (Table 3)—yet its topology matches ground truth while SegFormer’s collapses. Two models with nearly identical boundary-pixel overlap thus land at opposite extremes of the downstream metric. The reason is the kind of error: Cellpose returns closed cell instances whose borders merely sit a pixel or two off the annotation (low IoU, intact topology), whereas SegFormer leaves gaps that merge cells (low IoU, destroyed topology). Pixel IoU cannot distinguish these cases; the topology measurement can. How a segmenter represents cells (closed regions versus boundary maps), not its IoU, determines whether autonomous tissue analysis is possible. Because the epithelial results come from a single recording, this conclusion should be confirmed on independent tissue.

### D. SAM: A ZERO-SHOT NEGATIVE CONTROL

Applied without training, SAM scores 0.17–0.31 IoU across the three datasets and is roughly 60–100× slower than either trained model (~ 1.6–1.8 s vs. 15–31 ms per image). Its mask proposals, optimized for natural-image objects, align with neither nuclei nor membranes without adaptation. A general-purpose foundation model is not, off the shelf, a substitute for a lightweight model trained on the target domain.

## VI. DISCUSSION

### A. WHY MEMBRANE IOU IS LOWER

IoU rewards recovering the interior of a shape. A filled nucleus is mostly interior, so a one-pixel boundary error changes the score little; a membrane is almost entirely boundary, with no interior to absorb the same error. The driver is the perimeter-to-area ratio: thin structures are maximally sensitive to small misregistration, and the membrane foreground is only ~ 32–35% of pixels even after dilation. A membrane IoU near 0.5 can correspond to a visually faithful boundary trace, whereas the same value on nuclei would be poor. This is why the epithelial row must be read against a lower membrane ceiling and never compared to the nuclei rows.

### B. PIXEL IOU DOES NOT PREDICT TOPOLOGY RECOVERY

The topology result (Section V-C) is the paper’s central finding, and the Cellpose baseline gives it its sharpest form. One might expect higher membrane IoU to imply better topology; the data refute even that. Across the four sources we see three distinct regimes. U-Net pairs high membrane IoU (0.82) with near-perfect topology. SegFormer pairs low IoU (0.56) with collapsed topology. Cellpose pairs an equally low derived-membrane IoU (0.57) with near-perfect topology—the same boundary-overlap score as SegFormer, the opposite downstream outcome. IoU therefore does not order the models by topology at all.

The discriminating factor is the kind of segmentation error, which IoU is blind to. A few breaks per cell are catastrophic: they let neighbours merge and corrupt every downstream neighbour count, so a model that leaves gaps (SegFormer) destroys topology even at moderate IoU. A model that returns closed cells whose borders are merely offset by a pixel (Cellpose) preserves topology despite the same IoU, because no cells merge. Pixel overlap cannot see this distinction; only a structural metric can. For pipelines that consume segmentation as structure, validation on topology matters more than IoU. Whether an architecture produces closed cells is the first-order design choice.

### C. IMPLICATIONS FOR AUTONOMOUS SYSTEMS

For an autonomous pipeline, a model that yields recoverable downstream structure is far more valuable than one that wins a pixel benchmark. Two of the three architectures tested do so—the trained CNN and the purpose-built instance segmenter—while the semantic transformer, despite a respectable IoU, does not. The lightweight CNN is additionally the most resilient across domains and the cheapest to run, making it the practical choice; but the broader lesson is that the evaluation metric, not just the model, must match what the pipeline actually needs.

## VII. LIMITATIONS

There are three caveats to these results. We quantify the first and third directly, as shown in Table 4.

**TABLE 4.** Robustness checks. Top: multi-seed IoU (mean *±* SD over three seeds) for all three datasets. Bottom: epithelial dilation comparison. U-Net’s membrane advantage holds across seeds and dilation settings; the nuclei differences are an order of magnitude smaller. *‡* U-Net’s undilated training is unstable (single, unseeded runs); the range reflects repeated trials rather than a single reproducible value.

|  | **U-Net IoU** | **SegFormer IoU** |
|---|---|---|
| *Multi-seed, mean±SD over 3 seeds (dilated)* |  |  |
| Epithelial (membrane) | 0.819 ± 0.024 | 0.558 ± 0.004 |
| BBBC039 (object) | 0.862 ± 0.011 | 0.845 ± 0.005 |
| DSB2018 (object) | 0.855 ± 0.002 | 0.851 ± 0.000 |
| *Epithelial dilation (3-seed mean vs. single undilated run)* |  |  |
| Dilated (1 px) | 0.819 | 0.558 |
| Undilated (raw)<sup>‡</sup> | 0.26–0.48 | 0.17–0.18 |

Dilation of the membrane target. The epithelial masks were dilated by one pixel before training. This thickens the raw one-pixel boundaries and increases membrane IoU. Comparing the undilated (`MEMBRANE_DILATE` = 0) result with the dilated one shows that dilation shifts U-Net from a highly unstable undilated range (0.26–0.48 IoU across repeated runs; see below) to a stable 0.819 IoU after dilation, and SegFormer from a consistent 0.17–0.18 to 0.558. This is a large shift that directly shows how much membrane IoU depends on boundary thickness. Importantly, this instability does not affect the ranking: U-Net still outperforms SegFormer under the dilated setting used throughout the paper, and even at its lowest observed undilated value, still comfortably exceeds SegFormer’s undilated plateau. On the undilated target, U-Net’s training is unstable. It peaks early on the sparse boundary and then continues to drift. As a result, the exact best-checkpoint IoU varies a lot from run to run rather than converging to a single stable value. SegFormer climbed slowly and consistently to a lower plateau.

Single time-lapse movie. The 71 epithelial frames are consecutive frames from one recording. Although the validation split is a forward-in-time block (the final 14 frames), frames near the split remain visually similar to training frames, so the epithelial scores are likely optimistic compared to fully independent tissue.

Run-to-run variability. We repeated training over three random seeds for all three datasets (see Table 4). The membrane gap is robust: U-Net 0.819 ± 0.024 versus SegFormer 0.558 ± 0.004 IoU (mean ± SD), so the approximately 0.26 IoU advantage is about an order of magnitude larger than the seed-to-seed variation. The nuclei comparisons are much closer: on BBBC039, U-Net has a small edge over SegFormer (0.017 IoU), and on DSB2018, U-Net has a small but consistent edge (0.004 IoU). So, architecture choice matters a lot for the membrane task and only a little for the object tasks.

## VIII. CONCLUSION

We compared U-Net, SegFormer, zero-shot Segment Anything, and the Cellpose instance segmenter across fluorescence membranes, fluorescence nuclei, and mixed-modality nuclei, and measured both pixel accuracy and the downstream tissue topology each segmentation yields. On filled-object (nuclei) tasks, the CNN and the transformer perform similarly; but on thin-membrane segmentation, the difference is clear in downstream results. U-Net and Cellpose both recover the ground-truth cell-neighbour distribution (within 0.5 and 1.5 points), whereas SegFormer loses nearly half its cells and its hexagonal fraction collapses from 63.8% to 14.4%. Tellingly, Cellpose and SegFormer reach nearly identical boundary IoU but opposite topology, so pixel overlap does not predict downstream structure. What matters is whether cells are recovered as closed regions. Segment Anything fails on all three datasets and runs roughly 60–100× slower. For autonomous epithelial tissue analysis, there are two main lessons: segmentation must be validated on the structure used by the pipeline rather than just on IoU, and a lightweight trained CNN provides that structure most efficiently and reliably.

## DATA AVAILABILITY

All three datasets used in this study are public. The Drosophila pupal-wing epithelium demo dataset is available from the TissueMiner project [1]. BBBC039 is available from the Broad Bioimage Benchmark Collection [8]. DSB2018 is available from the 2018 Data Science Bowl training set [7]. All code used for training, evaluation, membrane-mask construction, and topology extraction is publicly available at https://doi.org/10.5281/zenodo.21794845.

## ACKNOWLEDGMENT

The authors thank Dr. R. Etournay (Institut Pasteur) for the pupal-wing demo dataset and the TissueMiner framework, and Dr. S. Anyaso-Samuel (Department of Epidemiology and Biostatistics, University of South Carolina) for advice on the statistical reporting. All analysis code used for the methods in Section IV (the released notebooks) was generated with AI assistance (Claude, Anthropic; ChatGPT, OpenAI). The manuscript text in all sections was drafted and edited with the assistance of Claude, ChatGPT, and Grammarly (Grammarly, Inc.). The authors reviewed, tested, and verified all code and text, and take full responsibility for the content.

JADA ADGER is an undergraduate student in computer science at Benedict College, Columbia, SC, USA. She conducted research in the Resilient Autonomous Systems (RAS) Summer Research Program, funded by the Office of Naval Research, working on deep learning-based segmentation and Markov chain modeling of epithelial tissue topology. Her work on Markov chain analysis of Drosophila epithelium was selected for an oral presentation and a Travel Award at the 2027 Emerging Researchers National (ERN) Conference in STEM.

NAIMA NAHEED received the M.S. degree in physics from the University of Dhaka, Bangladesh, in 1996, the M.S. degrees in physics and mathematics from the University of Memphis, Memphis, TN, USA, in 2002 and 2004, respectively, and the Ph.D. degree in mathematics from the University of Memphis in 2009. She is currently a Professor of Mathematics in the Department of Engineering and Computer Science at Benedict College, Columbia, SC, USA, where she has been a faculty member since 2009. She was a U.S. Department of Energy Visiting Faculty Program Fellow at Los Alamos National Laboratory in 2022, and she leads the ONR-funded Resilient Autonomous Systems (RAS) summer research project at Benedict College. Her research interests include deep learning, digital image processing, image restoration, and stochastic modeling of epithelial tissue dynamics. She has mentored more than 26 undergraduate researchers and received the UNCF Henry C. McBay Faculty Research Fellowship in 2026. She is a member of SIAM.

